# Apparent low winter–spring survival of captive-propagated Delta Smelt (*Hypomesus transpacificus*) in the San Francisco Bay-Delta

**DOI:** 10.64898/2026.12.28.777202

**Authors:** Brian Mahardja, Leo Polansky, Lara Mitchell, Kristin K. Arend

## Abstract

Conservation aquaculture is increasingly used to prevent the extirpation of imperiled fish species, yet evaluating the post-release performance of captive-propagated individuals can be challenging for rare species in a large waterbody. In the San Francisco Bay-Delta, California, U.S.A., the endemic Delta Smelt (*Hypomesus transpacificus*) has experienced a steep decline in abundance, prompting annual winter-spring supplementation of hatchery-reared adults. Despite releases nearly doubling from 91,790 to 163,358 fish over the past three years, fish surveys have recaptured few individuals. To evaluate post-release survival, we developed a state-space model with zero-inflated observation process using abundance indices from a highly-intensive Delta Smelt monitoring program. We then compared the estimated survival against historical wild adult survival estimates. Our results indicated that survival of hatchery released adults fell between the historical wild minimum and mean survival estimates in the first of our three study years but dropped in the subsequent two years to levels similar to the lowest historical wild survival rate. Although the existing data prevented us from fully separating survey bias from immediate post-release mortality, our findings point towards an emerging winter-spring bottleneck in adult survival for the species. Addressing this new bottleneck will require targeted empirical studies, which may be best prioritized through a decision-support framework.

## Introduction

Native species worldwide are facing severe population declines driven by habitat loss, invasive species, and a myriad of anthropogenic stressors (Dudgeon et al. 2006). Halting or reversing these losses requires targeted management actions grounded in a robust understanding of the species’ life cycle—specifically, estimating survival at different life stages and identifying which act as critical bottlenecks to recovery (Caswell 2001). However, pinpointing these demographic bottlenecks for rare or endangered species can be notoriously difficult due to their rarity and associated monitoring challenges (Chadès et al. 2008). Species may persist at extremely low densities across vast spatial scales, and monitoring programs may face strict sampling restrictions to minimize catch (Jeliazkov et al. 2022, Mitchell et al. 2026). In some ecosystems, this task is further complicated by the introduction of captive-propagated individuals into wild populations amid shifting climate conditions and rapid environmental change.

A prime example of these species management challenges can be found in the San Francisco Bay-Delta, California, U.S.A., where conservation of the imperiled Delta Smelt (*Hypomesus transpacificus*) increasingly relies on releases of cultured fish into a highly dynamic, human-altered estuary. The San Francisco Bay-Delta (hereafter Bay-Delta) is a highly regulated and fragmented freshwater ecosystem. Once a vast expanse of tidal wetlands, rivers, and floodplains, the Bay-Delta and its watershed have been heavily modified by urbanization, agriculture, water diversions, levees, and dams (Whipple et al. 2012). The upper portion of the estuary currently hosts various water infrastructure projects that provide fresh water to over 20 million people and millions of acres of farmland, yet it is also home to a variety of native and endemic species (Hanak et al. 2011). A number of these species have experienced severe declines and are listed under the United States and California Endangered Species Acts (ESA) (CDFW 2024, USFWS 2024).

Delta Smelt is an annual, pelagic fish species that is restricted to the northeastern regions of the Bay-Delta where major freshwater inflows from the Sacramento and San Joaquin Rivers enter the estuary; it has experienced a steep decline in both demographic abundance and effective population size since at least the 1980s (Moyle et al. 2018, Polansky et al. 2019, Finger et al. 2026). Over the last two decades, the Delta Smelt has been intensively monitored and studied (Moyle et al. 2016, Polansky et al. 2019). Multiple life-cycle models have been developed for this short-lived species, now supported by a dedicated year-round monitoring program (Maunder & Deriso 2011, Rose et al. 2013, Polansky et al. 2021, Mitchell et al. 2026). Delta Smelt’s decline has also prompted an array of mitigation efforts, including tidal habitat restoration and large-scale flow actions aimed at addressing a seasonal bottleneck in juvenile Delta Smelt survival (Moyle et al. 2018, Sommer et al. 2020, Smith et al. 2021, Mahardja et al. 2026). Nevertheless, the Delta Smelt population continued to decline to less than 1% of its historic abundance (Hobbs et al. 2017).

As wild numbers plummeted to historical lows, conservation strategies expanded in 2021 to include releases of cultured fish to stave off extirpation from the wild (USFWS 2024). However, despite annual increases in release numbers, long-term fish monitoring surveys have recaptured few adult hatchery fish along with very few wild-born larvae and juvenile detections. Ongoing ecosystem changes, including warmer temperatures, altered hydrology, and the establishment and spread of invasive species (Davis et al. 2022, Huntsman et al. 2024), continue to reshape the estuarine dynamics. These persistent ecological perturbations necessitate the continuous re-evaluations of Delta Smelt biology, population status, and the long-term efficacy of management actions.

While hatchery propagation and rearing of Delta Smelt have achieved high survival to adulthood in captivity (Finger et al. 2018), little is known about how well hatchery-origin fish survive in the wild. In this study, we developed a state-space model using three years of monitoring data to estimate post-release survival rates of captive-propagated adult Delta Smelt. These survival rates were then compared to previously estimated survival rates of 29 wild cohorts from 1991–2019 (Polansky et al. 2024) to assess differences in winter survival between hatchery- and wild-origin fish. Overall, our objective is to advance Delta Smelt conservation management by informing the efficacy of recent supplementation efforts and determining whether winter-spring survival of hatchery-origin adults represents a critical demographic bottleneck. By linking release numbers to post-release survival outcomes, our quantitative framework contextualizes the species’ status and helps identify targeted research that we may need to pursue as we strive for a self-sustaining Delta Smelt population.

## Methods

### Study Species

Delta Smelt is a small (maximum fork length ∼70–80 mm), annual fish endemic to the tidal freshwater and low-salinity estuarine habitats of the Bay-Delta (Moyle et al. 2016). Distributed primarily from the Carquinez Strait upstream into the Sacramento-San Joaquin Delta, its spatial distribution varies dynamically with seasonal and interannual hydrology (**Figure 1**). Under the region’s Mediterranean climate, precipitation is concentrated in the cooler winter and spring, while summer and autumn remain dry. Juvenile Delta Smelt rear predominantly in brackish water (1–6 psu) during the warm summer–autumn months, though a subset of the population remains in fresh water year-round (Hobbs et al. 2019). Adult Delta Smelt migrate upstream into freshwater spawning areas following initial freshwater inflow pulses associated with winter storms (Sommer et al. 2011). Spawning occurs primarily in winter and spring (February to May), after which larvae emerge and gradually move downstream into brackish habitats during late spring and early summer (May to July) to complete their annual life cycle (Dege & Brown 2004, Damon et al. 2016, Moyle et al. 2016).

**Figure 1.**
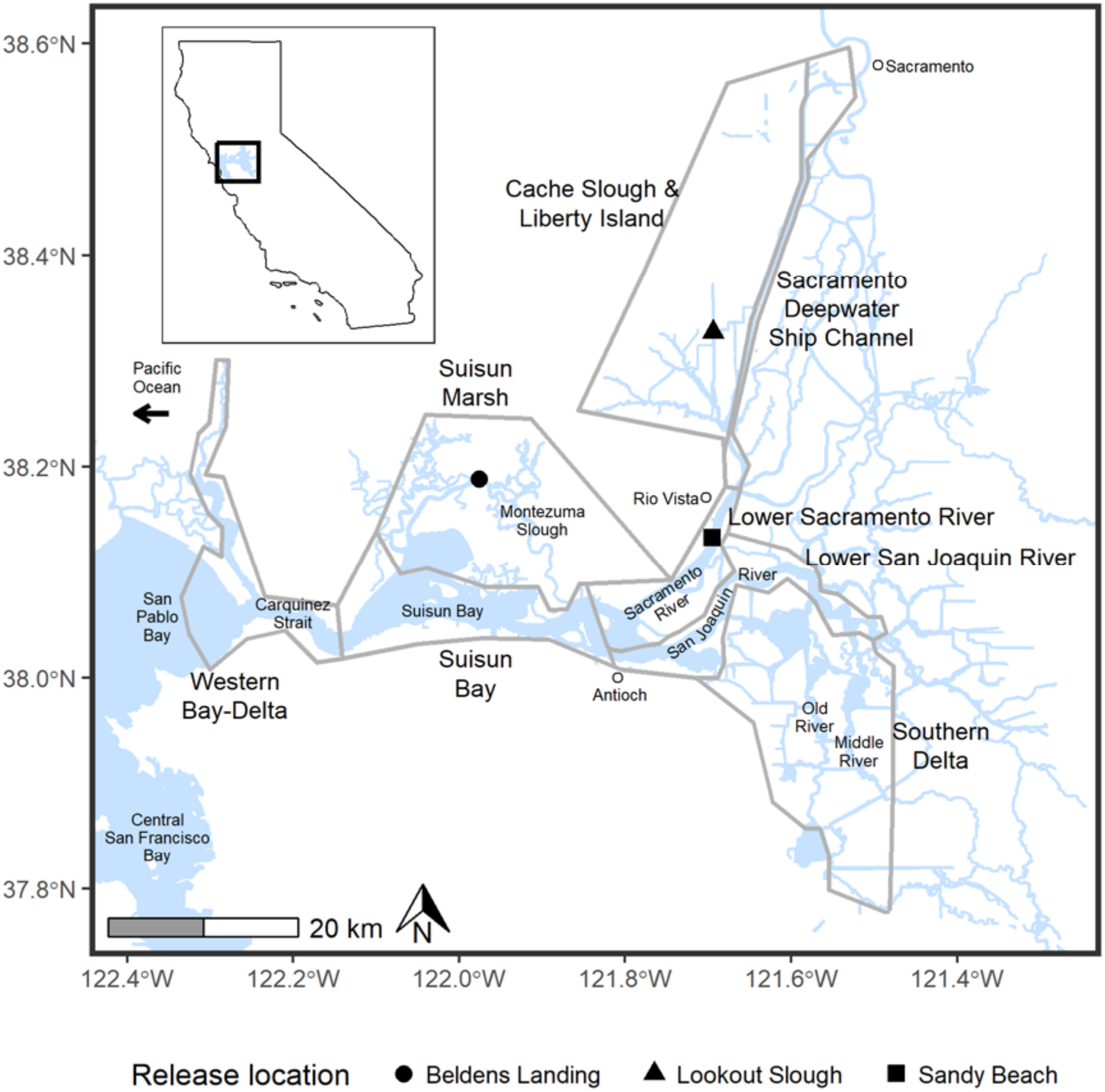
Map of the San Francisco Bay-Delta with open circles indicating key city locations, and solid shapes indicating hatchery Delta Smelt release locations.

The wild population of Delta Smelt has continued to decline in the last decade to near extirpation in 2021, and the species is now considered to be conservation-reliant (USFWS 2024). A reintroduction program for annual supplementation of the wild population was initiated as a collaboration between the U.S. Fish and Wildlife Service, California Department of Fish and Wildlife, U.S. Bureau of Reclamation, California Department of Water Resources, and the University of California Davis. Winter supplementation of hatchery-raised adult Delta Smelt began with ∼ 55,700 adults released in water year (WY) 2022 (October 1, 2021 – September 30, 2022) and has increased each year to ∼ 163,000 adults released in water year 2026 (water year *y* is used as defined by the United States Geological Survey as the interval from October 1 of year *y-1* to September 30 of year *y*) (**Table 1**). These winter releases have occurred between November and the subsequent February, with the exact timing varying between water years. The near extirpation of the wild population, combined with five years of hatchery supplementation suggests that most if not all wild-caught individuals today are likely to be hatchery released individuals or to have hatchery ancestry (USFWS 2024).

**Table 1.** Information on hatchery-reared Delta Smelt releases by release year, including range of dates, number of fish, and locations.

| **Release year** | **Range of release dates** | **Total number of fish released** | **Release locations** | **Date range used in construction of abundance indices** |
|---|---|---|---|---|
| WY 2024 | November 15, 2023 – January 31, 2024 | 91,790 | Sandy Beach | November 15, 2023–March 28, 2024 |
| WY 2025 | November 18, 2024 – February 3, 2025 | 124,982 | Lookout Slough, Sandy Beach | November 18, 2024–March 28, 2025 |
| WY 2026 | November 4, 2025 – December 16, 2025 | 163,358 | Belden’s Landing, Sandy Beach | November 4, 2025–March 26, 2026 |

### Data Collection and Abundance Indices

Weekly abundance indices of hatchery-released Delta Smelt, and corresponding standard errors, were constructed using data collected by the Enhanced Delta Smelt Monitoring Program (EDSM) (USFWS et al. 2026). These were then used as input data for a state-space survival model (see Survival Model section). Most hatchery Delta Smelt have so far been released between November and February during the adult life stage just prior to the main period of spawning and subsequent senescence. Therefore, we focus this study on the months from November through the end of March. During these months, EDSM conducts Kodiak trawl sampling in seven to eight spatial strata covering the southern inland portion of the Bay-Delta, the lower sections of the San Joaquin and Sacramento rivers, the Sacramento Deep Water Ship Channel and Cache Slough Complex in the north, and Suisun Bay and Marsh in the west, with opportunistic sampling extending into eastern San Pablo Bay conditional on the location of brackish habitat (**Figure 1**). Additional details on EDSM data collection protocol can be found in Mitchell et al. (2026) and USFWS et al. (2026).

We restricted our dataset and analysis to the three most recent water years (2024 through 2026) so that parameter estimates in the survival model better reflect contemporary release practices and ecosystem conditions. During this time, Delta Smelt releases have occurred at sites in Suisun Marsh, the lower Sacramento River, and Cache Slough (**Figure 1, Table 1**). Earlier release cohorts involved more exploratory, multi-method pilot releases (e.g., release from enclosures after acclimation). In contrast, for the last two water years (WY 2025 and WY 2026), the Delta Smelt supplementation program established a more standardized operational protocol relying exclusively on dedicated fish release trailers. Limiting the focus to the last three water years helps minimize factors driven by early methodological artifacts and ensures our demographic inferences represent results from the ongoing supplementation program.

Abundance indices were calculated following the methods described by Mitchell et al. (2026), which involves modeling week- and stratum-specific Delta Smelt catch densities, multiplying the densities by estimates of water volume assumed to be inhabited by Delta Smelt, and summing over strata for a weekly total. In this analysis, we included only hatchery-origin Delta Smelt, and, for a given water year, used data collected between the date of the first release through the end of Kodiak trawl sampling at the end of March (**Table 1**).

Fish directly released for supplementation either had a physical mark (a visible implant elastomer or adipose fin clip) or were identified through parentage genetic analysis after recapture. Physically marked fish were assigned to the release cohort of the recovery year under the working assumption of negligible multi-year adult survival (e.g., adipose-clipped individuals recovered in WY 2025 were assigned to that release cohort, despite potential longevity overlap with WY 2024 releases). All Delta Smelt released in WY 2026 were physically unmarked and identified strictly via genetic parentage assignment, with two exceptions: one individual fish caught on November 17, 2025 that did not assign to hatchery parentage and another fish caught on December 4, 2025 whose genetic testing failed, potentially due to specimen degradation. The latter fish was treated as a hatchery released fish.

### Survival Model

A state-space model was developed to estimate year-specific daily survival rates of the hatchery released Delta Smelt populations. The state-space model framework includes two separate models, one describing the process of releases and their subsequent survival that determine the actual abundances through time (i.e., state process), and one describing the observations of these abundances through time (i.e., observation process) (Newman et al. 2014). This allows separate time intervals for the two models, which is necessary because hatchery releases occur on the time scale of a day, while monitoring sufficient to estimate a population size takes several days (Mitchell et al. 2026). It also allows a zero-inflated observation model, important because abundance indices are sometimes zero whereas the underlying true abundance is not (as evidenced by subsequent non-zero indices).

The state process model links fish released in water year *y* and day *t* specific abundances through time by *N*_*y,t*+1_ = *N*_*y,t*_*s*_*y,t*_ + *r*_*e,y,t*_*s*_*e,y*_ where *s*_*y,t*_ is the daily survival, *r*_*e,y,t*_ is the known number of released fish on release event *e*, and *s*_*e,y*_ is the initial survival of the released individuals before they undergo longer-term survival processes captured by *s*_*y,t*_. Note that the daily survival term is applied to a given release group starting the day after the release occurs. Factors affecting *s*_*e,y*_ could include direct or indirect (i.e., stress-induced) mortality due to transport and release methods, an inability to acclimate to environmental conditions, or an inability to evade predation. We do not specify an exact form for *s*_*e,y*_ here because we lack specific information to estimate it and it will become confounded with the abundance index bias parameter in the observation model (see Model Inference and Discussion sections).

Daily survival is modeled as a logit-normal random variable, logit(*s*_*y,t*_) = *μ*_*y*_ + *σ*_*p,y*_*ε*_*y,t*_ where *ε*_*y,t*_ is a standard normal random variable, parameterized to facilitate estimation (Betancourt & Girolami 2013). Cohort year specific parameters *μ*_*y*_ and *σ*_*p,y*_ control the logit-scale mean and process variance, respectively, with year specific values to account for inter-annual differences in the habitat quality and potential water year specific suitability for the fish released to the wild. For each water year, the state process model initializes on the day of the first release with *N*_*y*,1_ = *r*_*e*=1,*y*,1_*s*_*e*=1,*y*_ and then makes predictions through March 31.

The observation process model describes the distribution of the weekly abundance indices 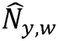 conditional on the latent abundance estimate *N*_*y,t*(*w*)_, where *t* (*w*) is the Wednesday of the week of the estimates. Because weekly abundance indices were sometimes zero (when no fish were caught in a given week), they were modeled as following a zero-inflated log-normal distribution. Observation process model parameters are *π*_*y*,0_, the probability that the index is zero, and *ψ*, an abundance index bias factor (generally presumed to be less than 1 and captures uncertainty about the true habitat volume by which to expand catch density and gear efficiency, whereby not all fish in the path of the net are necessarily captured), so that the expected value of a non-zero index is 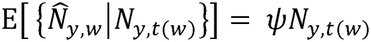 . For each non-zero abundance index, *σ*_*o,y,w*_ = (log (1 + *CV*_*o,y,w*_))^1/2^, where 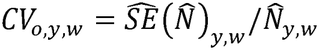 is the coefficient of variation of the index obtained as part of the abundance index methods (Mitchell et al. 2026) external to the model fitting here. The probability of the abundance indices given the true abundances are

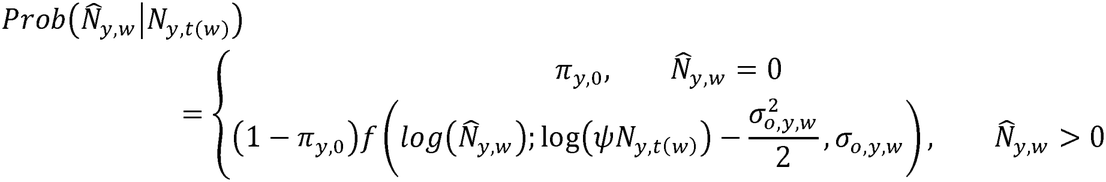

where *f*(*x*; *μ, σ*) is the normal probability distribution function of *x* with mean and standard deviation parameters *μ* and *σ*, respectively.

### Model inference

Without information to estimate the release event specific survival rates *s*_*e,y*_, we assume they are a constant *s*_0_ (relaxing this assumption does not necessarily allow estimation-see Discussion). Then the effective number of released fish becomes *r*_*e,y,t*_*s*_*e,y*_ = *r*_*e,y,t*_*s*_0_ and the latent abundance can be written as *N*_*y,t*(*w*)_*s*_0_. As parameters *ψ* and *s*_0_ only occur as a product, they are not separately estimable; that is, the shift (but not the time trend) in estimated indices compared to a given prediction based on a release total and a daily survival value applied to it could be because *ψ* < 1, *s*_0_ < 1, or a combination of both. Given the data and model used here, we limit statistical inference to the parameter *η* = *ψs*_0_.

The model was formulated within a Bayesian framework for inference, with prior distributions specified for each parameter as follows:

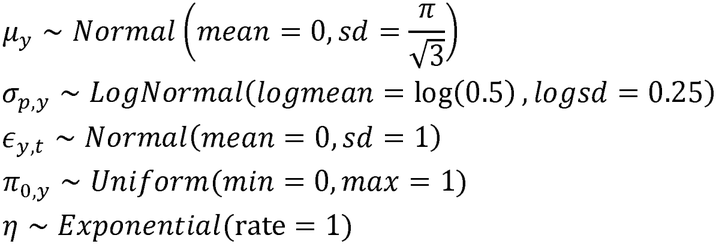

The prior for *μ*_*y*_ was motivated to ensure the induced distribution of *s*_*y,t*_ on the natural scale with zero process variation was approximately uniform over the interval 0 to 1 (Newman et al. 2025). The model was fit using Stan (Stan Development Team 2026) via the interface *cmdstanr* (Gabry et al. 2025) in R (R Core Team 2026). Note that the prior on *η* allows for the possibility of *ψ* > 1.

Four chains were simulated, each with a warmup of 10,000 iterations and then a subsequent 2,000 iterations retained for posterior sampling, with parameters initialized using random values according to their prior distributions. The maximum tree depth (set at 15) and target acceptance rate (0.95) were the primary tuning parameters explored to ensure the recommended posterior convergence checks were achieved and no fitting warnings were reported. We also conducted an additional posterior predictive check by simulating replicate abundance indices from a log-normal distribution parameterized by each posterior draw and comparing their distributions to the observed 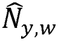 .

Note that in the absence of process variation (i.e., daily survival is constant), with a release event day 0 survival *s*_0_, no zero inflation in the observation model, and assuming only a single release event for notational simplicity, the states can be written as 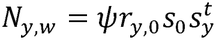 and the model can be written in the form of a log-linear regression in time *t* with expected value 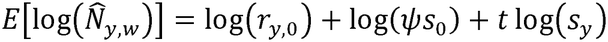 where *s*_*y*_ = logit^−1^(*μ*_*y*_), the constant log(*r*_*y*,0_) is treated as an offset, and the intercept and slope parameters are log(*ψs*_0_) and log(*s*_*y*_), respectively. Since the covariate *t* does not have a mean of zero and continues to count forward, we expect some covariance between the estimates of the *ψ* and *μ*_*y*_ parameter (where the slope and intercept become mathematically anchored to one another).

### Comparison with wild-origin in situ population survival rates

To evaluate how our survival estimates for hatchery-released Delta Smelt fare against the historical baseline of wild fish during the winter–spring period, we compared them against the winter seasonal survival rates estimated by Polansky et al.’s (2024) Delta Smelt life cycle model (Appendix C, Table C.1). This Delta Smelt life cycle model was fit using decades-long monitoring data on the wild population of Delta Smelt (1991-2019), providing insight into the range of survival rates experienced by wild-origin Delta Smelt across inter-annual variability in habitat conditions. We selected the mean (0.53), minimum (0.09), and maximum (0.96) winter adult survival estimates from Polansky et al.’s (2024) modeled historical cohorts from 1991 to 2019 for comparison purposes. To place these estimates on an equivalent temporal scale, we converted the cumulative 120-day winter survival estimates from Polansky et al. (2024) (spanning November 1 to February 28) to daily survival rates by raising each seasonal estimate to the power of 1/120 and to monthly survival rates by raising the same estimates to the power of 31/120.

Cumulative survival estimate distributions for *t* = 1 (day), *t* = 31 (monthly), and *t* = 120 (seasonal) were extracted in two ways. First, deterministic predictions were calculated as *s*_*deterministic,y,i,t*_ = logit^−1^(*μ*_*y,i*_)^*t*^ for year *y* over *t* days, where *i* indexes a sample from the marginal posterior distribution of *μ*_*y*_. A second distribution of survival estimates that included realized stochasticity, that is, the estimated values of *ϵ*_*j*_ given the data, were computed as 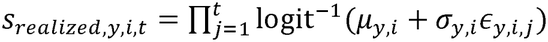 where *i* indexes a sample from the joint posterior distribution of all parameters, and *j* indexes the day. The first *t* days were used when computing a realized survival out to a given value of *t*. The distributions include parameter estimate uncertainty and, for the realized survival distributions, process variability. Given *μ*_*y,i*_ is generally above 0 (median daily survival greater than 0.5), we expect the effects of stochasticity on any given day to increase the variation while decreasing daily survival, on average, following Jensen’s inequality.

## Results

Within just the three release cohorts (WY 2024, WY 2025, WY 2026), total release numbers of hatchery-reared Delta Smelt numbers nearly doubled from 91,790 to 163,358 (**Table 1**). However, sampling and weekly abundance indices from the EDSM survey suggested that the estimated abundance in the wild fell far below the total numbers of fish released, as well as the trajectories projected under historical wild adult Delta Smelt winter survival rates (**Figure 2**). Delta Smelt observations in the wild during these three winters were also low enough to result in multiple weeks where abundance indices were zero (**Table 2**).

**Table 2.** Summary of the total number of abundance indices 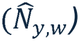 used in model fitting, the total number 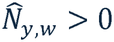, the number of times the adjusted point estimate 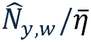, where 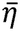is the posterior mean of the parameter η, is within the latent abundance estimate credible interval, and the number of times the adjusted observation interval 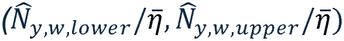 overlaps with the latent abundance 95% central posterior interval. Compare with Figure 3.

| Water year | Total estimates | Total positive | Proportion of 0 | Total positive point estimate inside | Total CI overlap |
|---|---|---|---|---|---|
| 2024 | 13 | 7 | 0.46 | 5 | 7 |
| 2025 | 12 | 10 | 0.17 | 4 | 9 |
| 2026 | 18 | 15 | 0.17 | 6 | 13 |

**Figure 2.**
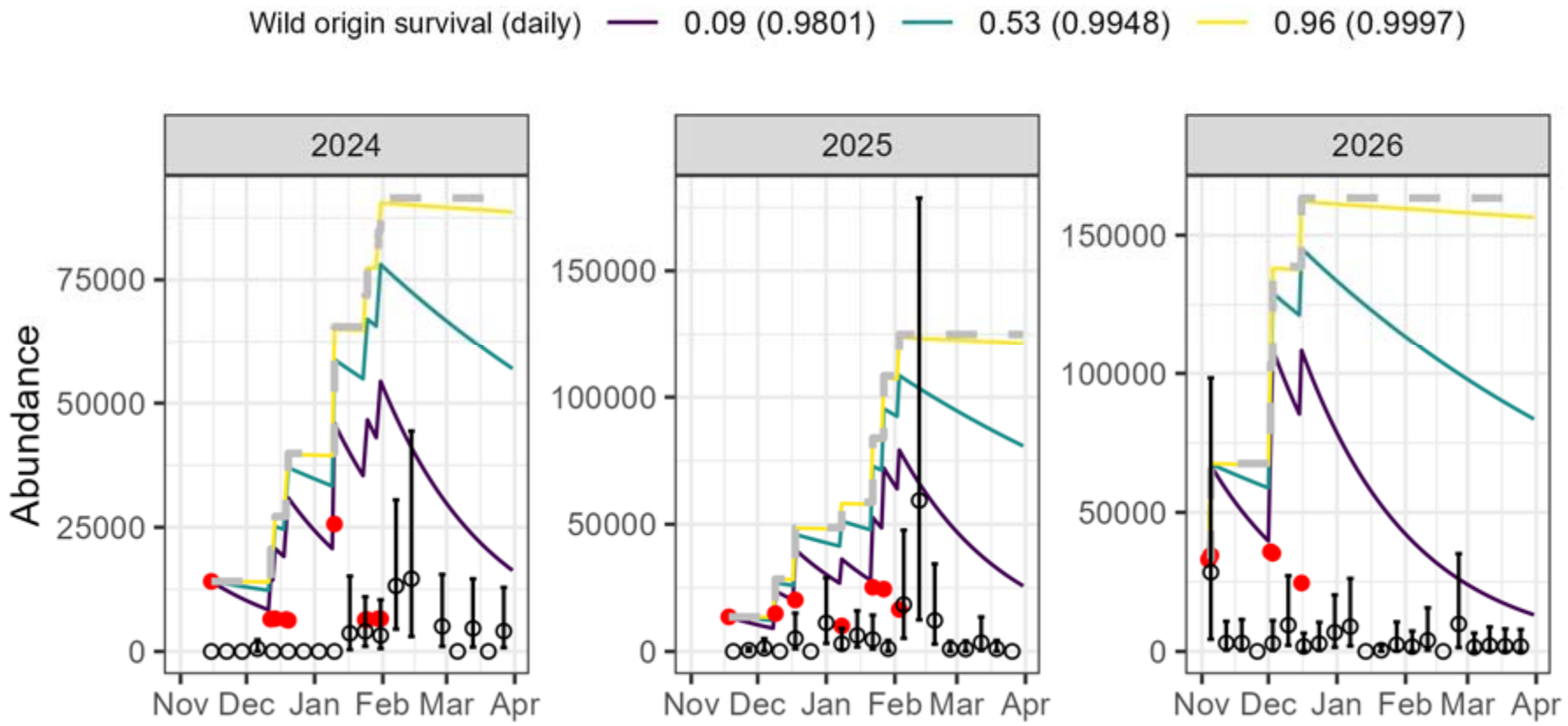
Release numbers, abundance indices, and wild-origin based model predictions through time for the three water year releases. Estimated abundance indices from monitoring are indicated by open circles with confidence intervals (vertical lines) shown when values are above zero. Red dots indicate the total number of fish released at a given release event, and grey dashed lines indicate the cumulative number of fish released up to that date. Solid colored lines are predicted abundance based on Polansky et al.’s (2024) winter survival rates (ranging from minimum, mean, to maximum survival rates —see legend key for values).

The survival model converged and did not indicate sampling problems. Model-estimated latent abundance distributions contained non-zero empirical estimated abundances fewer than half the time, but credible intervals of the latent abundances and abundance indices nearly always overlapped (**Table 2, Figure 3**). Parameters determining daily survival indicated a drop in the expected survival in WY2025 and 2026 compared to 2024, while process variation remained relatively constant across years (**Table 3, Figure 4**). The observation model zero inflation parameters *π*_0,*y*_ well-approximated the empirical proportion of abundance indices that were zero (**Table 2, Table 3**). The estimate of *η*, the product of gear bias and initial release survival, was less than one (**Table 3, Figure 4**), consistent with a downward shift in the cumulative release totals and the abundance indices. As expected, parameter joint posterior distributions suggest that some correlation exists between the survival parameter *μ*_*y*_ and the product of initial release survival and gear bias *η* (**Figure 5**).

**Table 3.** Posterior distribution statistics for the fixed effect parameters in the survival model. Lower and upper estimates represent the 2.5 and 97.5 percentiles of the central credible intervals, respectively.

| Parameter | Mean | Standard deviation | Lower | Upper |
|---|---|---|---|---|
| *μ*<sub>2024</sub> | 4.49 | 0.56 | 3.64 | 5.85 |
| *μ*<sub>2025</sub> | 3.94 | 0.51 | 3.17 | 5.16 |
| *μ*<sub>2026</sub> | 3.89 | 0.24 | 3.47 | 4.41 |
| *σ*<sub>*p*,2024</sub> | 0.51 | 0.12 | 0.3 | 0.79 |
| *σ*<sub>*p*,2025</sub> | 0.51 | 0.12 | 0.31 | 0.79 |
| *σ*<sub>*p*,2026</sub> | 0.51 | 0.12 | 0.31 | 0.79 |
| *π*<sub>2024</sub> | 0.47 | 0.13 | 0.23 | 0.71 |
| *π*<sub>2025</sub> | 0.21 | 0.10 | 0.05 | 0.45 |
| *π*<sub>2026</sub> | 0.20 | 0.09 | 0.06 | 0.40 |
| *η* | 0.19 | 0.05 | 0.11 | 0.31 |

**Figure 3.**
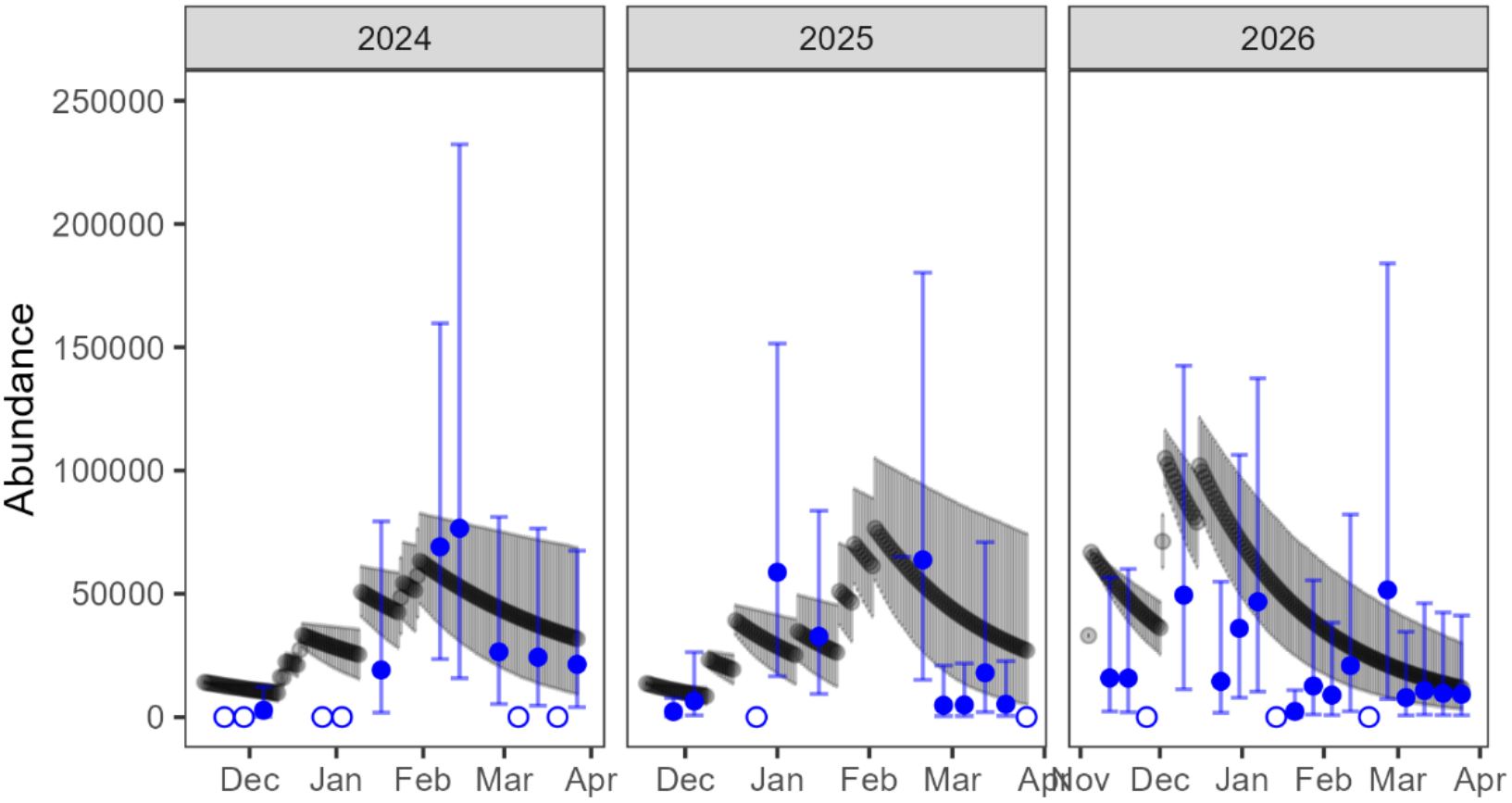
Model latent abundance values N_y,t_ based on marginal posterior distributions in grey (mean at the points with lines extending to the posterior 2.5 and 97.5 percentiles). Abundance indices used in model fitting divided by 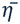, the posterior mean of η (blue circles, open if the estimate is 0, filled if the estimate is > 0) with error bars extending between the lower and upper confidence intervals (also adjusted by a factor of 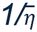 . An adjusted estimate on February 12, 2025 was larger than 250,000, and therefore not shown for easier visualization.

**Figure 4.**
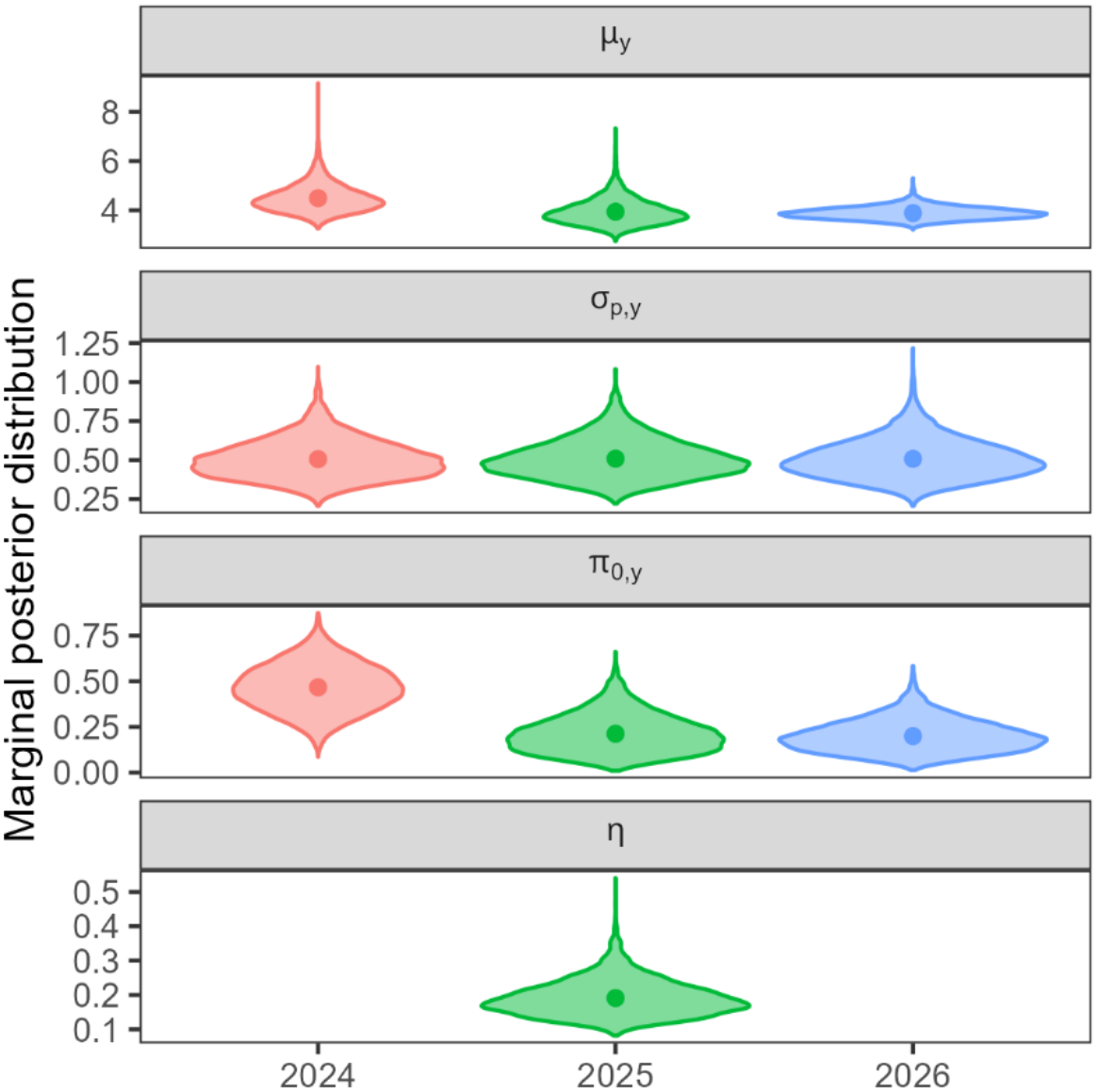
Marginal posterior distributions of fixed effect parameters as violin plots with points at posterior means. Colors were included only for ease of comparison. The η parameter is constant across years and the values are shown at year 2025 for figure compactness.

**Figure 5.**
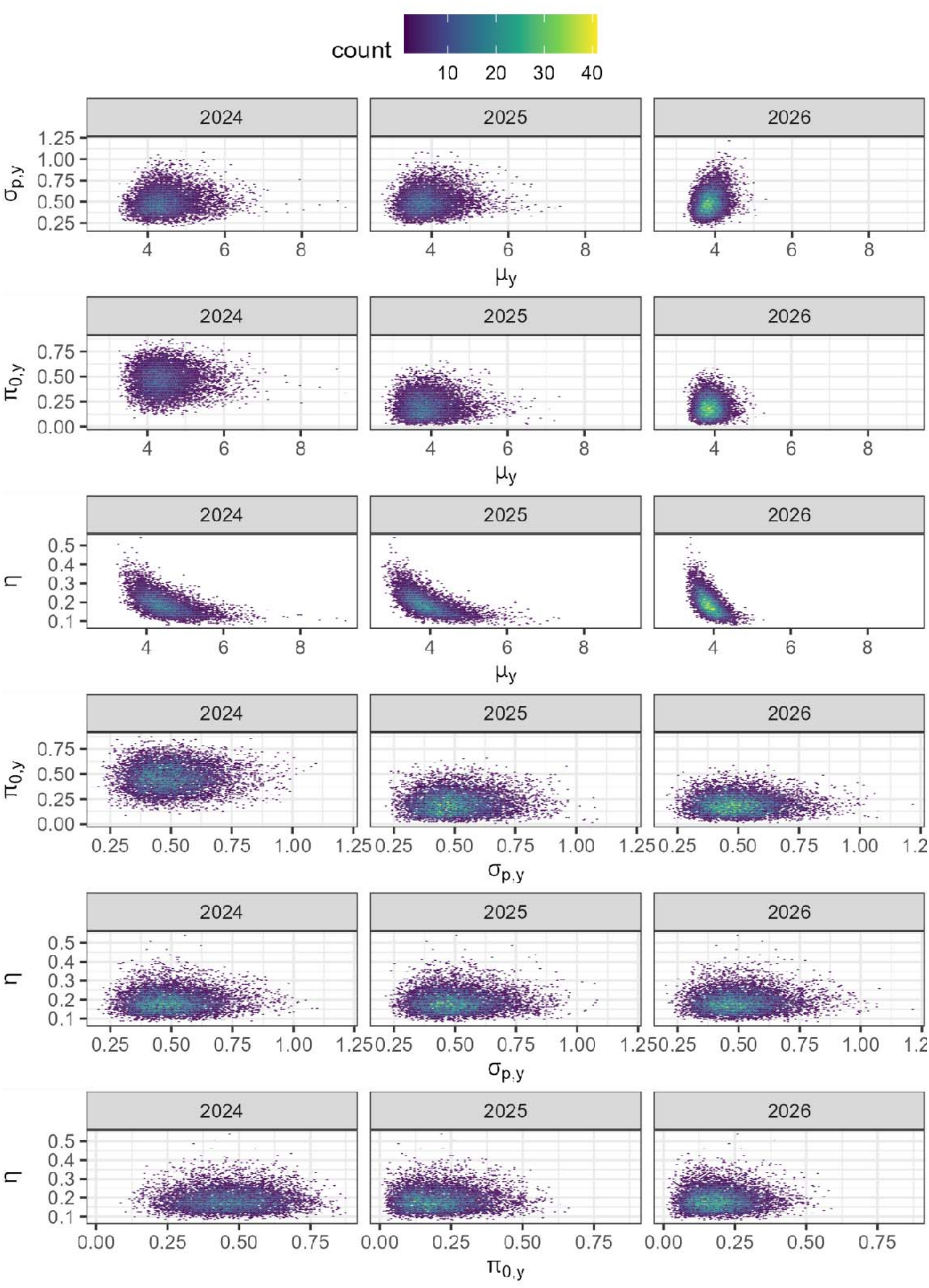
Joint posterior distributions between all fixed effect parameters. Colors are according to count density as shown in the top legend key.

The model also indicated that estimates of baseline daily survival (*μ*_*y*_) vary by release cohorts. The WY 2024 release cohort exhibited highest logit-scale mean survival (*μ*_2024_ = 4.49), whereas subsequent cohorts experienced a notable drop in estimated survival (*μ*_2025_ = 3.94 and *μ*_2026_ = 3.89). To illustrate the estimates on the natural scale, and on more intuitive time scales, the daily survival rates and their monthly and seasonal timesteps distributions are shown in **Figure 6**. This shows a notably higher survival for the WY 2024 cohort (**Figure 6**). When compared against historical baseline of wild adult Delta Smelt winter survival from Polansky et al. (2024), the estimated survival for the WY 2024 cohort fell within the expected range between the lowest and mean historical winter survival rates. In contrast, survival for both WY 2025 and WY 2026 cohorts aligned more closely to the absolute minimum wild survival rate historically observed (**Figure 6**).

**Figure 6.**
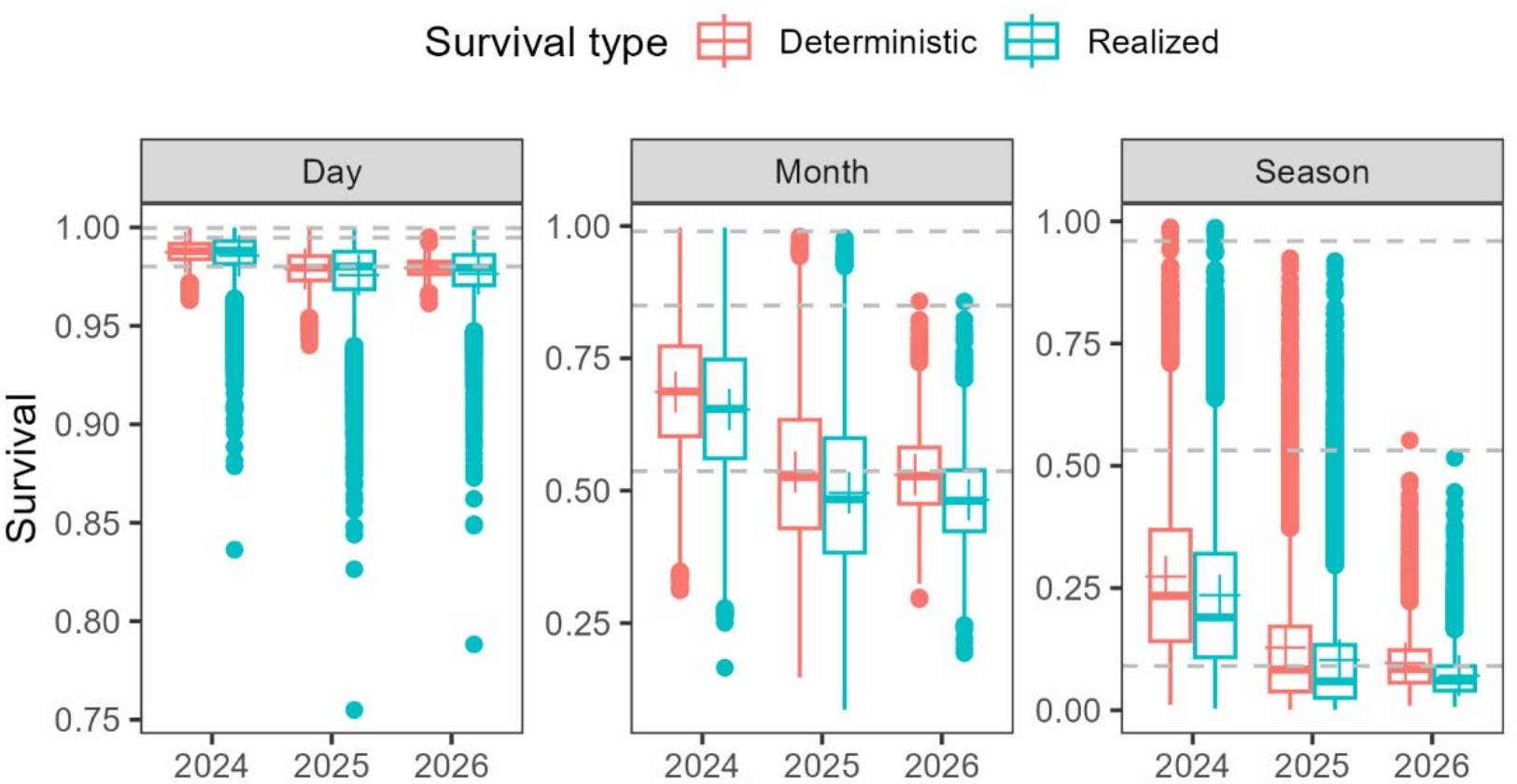
Tukey boxplots of survival posterior distributions by type (deterministic or stochastic) over three time periods, day (t = 1 day), month (31 days), and season (120 days). Group specific averages are denoted by plus signs. Grey horizontal dashed lines are at the maximum (s_w_=0.96), mean (s_w_=0.53), and minimum (s_w_=0.09) estimates of seasonal s_w_ from the wild fish life cycle model based on cohort years 1991 through 2019. The daily horizontal lines are at 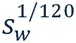 for the Day and 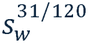 for the Month panels.

Although survival rates varied across years, process variation remained fairly constant, with mean estimates of 0.51 across all three release cohorts (Table 3, Figure 4). The inclusion of process stochasticity in our realized survival simulations consistently depressed median survival rates relative to deterministic predictions across all three timescales, a result of Jensen’s inequality given the survival curves are concave (down) in a region of the *μ*_*y*_ posterior values. At the daily time scale (*t* = 1), where survival rate is bounded near the upper limit of 1, process variation introduced a pronounced downward tail of low-survival outliers. Across the full November-February season (*t* = 120), the cumulative effect of daily environmental stochasticity appeared to shift the realized interquartile range closer to zero compared to deterministic projections, further reducing the probability of moderate-to-high winter survival.

## Discussion

Delta Smelt likely owes its continued persistence in the Bay-Delta to proactive conservation aquaculture. Captive propagation enabled population supplementation as the wild population faced outright extirpation, while the high-resolution sampling via the EDSM program confirmed the post-release presence and spatial distribution of these cultured fish. Although winter–spring releases of captive-propagated adults have maintained detectable numbers of Delta Smelt in the estuary, our analyses here indicated an unexpected demographic bottleneck of winter survival that is most comparable to the historical low end of the estimated winter survival distribution of wild-origin adults. This disconnect between the historical ecology of wild Delta Smelt and the current demographic reality highlights a common challenge with endangered species conservation: even with the best science and monitoring, our understanding of heavily altered ecosystems inherently lags behind ongoing anthropogenic and climatic shifts (Milly et al. 2008, Dietze et al. 2018). .

Historical demographic relationships derived from wild populations may not necessarily hold for hatchery-origin fish abruptly introduced into a continuously changing estuary. Throughout much of the Delta Smelt population’s decline, research and population models identified juvenile survival through the summer–fall as the critical bottleneck in the life cycle of Delta Smelt (USFWS 2008, Feyrer et al. 2011, Bever et al. 2016, Zhang et al. 2022, Polansky et al. 2024, NAS 2026). Consequently, management actions in the Bay-Delta have focused primarily on increasing summer-fall juvenile survival (Sommer et al. 2020, CDFW 2024, NAS 2026). However, our results suggest that under current supplementation practices, winter-spring adult mortality in the last two years exceeded predictions from previously established Delta Smelt life-cycle models (Polansky et al. 2024). This is corroborated with monitoring of subsequent cohorts, in which EDSM has detected few wild-born offspring following the spawning period in spring and summer (USFWS et al. 2026). While this scarcity of wild-born offspring is logically consistent with low survival of released adults, reduced per-capita recruitment rates of captive-propagated fish may also be a contributing factor. Nevertheless, these patterns collectively point to a severe demographic bottleneck during the winter–spring period that is limiting early life-stage recruitment in the wild. Given that relatively few individuals are likely to remain in the system to benefit from actions targeted during the summer-fall months, understanding and addressing factors limiting the survival of hatchery-reared adults in the wild appears to be a more proximate management need.

Some assumptions and identifiability constraints bear discussion when interpreting our survival estimates. A key caveat of our specific state-space model is that it cannot fully separate abundance index bias (*ψ*) from immediate post-release survival (*s*_0_), estimating only their product via *η* (where *η* = *ψs*_0_). This reflects lack of data about these parameters, which would necessitate gear efficiency studies for *ψ* and more targeted survival studies around release sites for *s*_0_. The low abundance indices we observed likely reflect a combination of imperfect detection and high initial post-release mortality. However, no clear mechanism exists by which Kodiak trawl gear efficiency would systematically worsen over the course of a season or drop substantially between years under standardized operating protocols. Moreover, because *η* absorbs any immediate post-release mortality (*s*_0_), *η* likely overestimates the magnitude of observation bias (*ψ*). In reality, *s*_0_ is likely lower than 1 given the potential for some level of direct (e.g., injury, predation) and indirect (e.g., handling or physiological stress) mortality during or shortly after release (Henderson & Letcher 2003, Lorenzen et al. 2012, Mensinger et al. 2025). Nonetheless, under the existing modeling framework, we cannot partition between immediate post-release survival (*s*_0_) and subsequent daily mortality across the season (*μ*_*y*_). Beyond inference about population processes gleaned from the particular model given the available data here, our work helps identify studies that may be necessary to fully evaluate conservation actions, particularly the need for better understanding immediate post-release survival (*s*_0_).

Inference about initial survival is challenged by our lack of data on survival and dispersal during the first week following release. Upon release, captive-propagated Delta Smelt are likely to be concentrated near release locations and require time to disperse at spatiotemporal scales that EDSM is designed to sample. As a result, abundance indices generated immediately post-release may be heavily biased due to localized fish aggregations, which limits the interpretation of *η* and highlights the trade-off between including and excluding the first week of post-release monitoring. We note that adding further structural complexity to the model will not improve inference without additional empirical data; for example, estimating *s*_0_ as a random effect will not alleviate its confounding with *ψ*, but modeling *s*_0_ as a function of informative covariates, or incorporating externally-derived information on *s*_0_ or *ψ*, could help separate the two quantities. Ultimately, joint inference about *s*_0_ and *ψ* would likely require tracking of release event-specific covariates (e.g., transport conditions, river conditions, or local predator indices) and gear efficiency studies, although the latter are difficult to carry out in practice given catch are far and few in between.

Beyond sole reliance on information from catch of unmarked fish subsequent to release events, estimation of adult post-release survival may benefit from integrating mark-recapture information alongside EDSM monitoring for parameter estimation (Besbeas et al. 2002, Hostetter et al. 2018). For example, catch per unit effort was used alongside information gathered from laboratory studies, mark-recapture studies, and expert opinion, to help optimize management actions for Rio Grande Silvery Minnow (*Hybognathus amarus*) in New Mexico (Yackulic et al. 2022). Preliminary analyses of marked Delta Smelt within a mark-recapture framework were met with limited success due to very low recapture rates (W. Smith and L. Mitchell, personal communications). However, efforts are ongoing to develop acoustic tag technology and detection arrays for Delta Smelt that would be suitable for better understanding post-release survival processes.

The model analyzed here did not attempt to identify root causes determining survival rates. Identifying the mechanisms driving low post-release survival and the subsequent low larval recruitment will be essential for determining whether and how future supplementation efforts can be improved. This demographic bottleneck likely stems from an interaction between hatchery-related and environmental factors. Hatchery practices and domestication selection may alter key behaviors in cultured fish such as feeding, shoaling, migration, predator avoidance, and/or the timing and success of spawning (Araki et al. 2007, Lorenzen et al. 2012). Meanwhile, some release strategies and locations may expose fish to acute post-release predation and/or unfavorable ambient conditions. If a goal of hatchery management is to produce fish as similar to the wild-origin population as possible, then existing habitat stressors faced by the historical wild population will likely remain salient to the hatchery-origin population. However, the Bay-Delta has also been undergoing systematic changes in the past half century, and some environmental stressors may be more manageable than others. Reduction in sediment supply and proliferation of invasive aquatic vegetation have reduced the turbidity that Delta Smelt need to avoid predation and forage (Schoellhamer 2011, Ferrari et al. 2014, Hestir et al. 2016), warmer temperatures may truncate the Delta Smelt maturation window and lead to poor recruitment (Brown et al. 2016), and introduced species both new and old continue to reshape the food web (Mahardja et al. 2020, Davis et al. 2022, Stinson et al. 2026).

Given this broad array of candidate hypotheses—and the reality that some estuarine stressors are far more manageable than others—prioritizing future research requires framing the problem explicitly around management decisions rather than solely around explaining mortality or improving parameter identifiability. Ideally, such a decision problem would evaluate actions across every Delta Smelt life stage to maximize the long-term probability of population persistence; however, a more tractable scope is perhaps to focus on optimizing the supplementation program itself. Under a formal decision-analytic framework, scientific uncertainties are evaluated in terms of their “Value of Information”: the expected gain in management performance (e.g., adult Delta Smelt survival, or ultimately the species’ probability of persistence) achieved by resolving an uncertainty prior to choosing an action (Runge et al. 2011, Canessa et al. 2015, Mahardja et al. 2026). In essence, Value of Information is highest when competing hypotheses about the mechanisms limiting survival imply different optimal supplementation strategies. For instance, if low apparent survival is driven primarily by acute post-release mortality related to transport stress, modifying release protocols (e.g., better acclimation prior to release) would likely yield the greatest survival benefit; conversely, if low post-release mortality is largely due to domestication effects, managers might achieve better outcomes by adjusting hatchery rearing practices that better condition fish for the wild instead. Structuring empirical studies around these decision-relevant hypotheses ensures that limited monitoring and research resources target uncertainties capable of changing supplementation strategies, rather than simply documenting drivers that managers cannot feasibly alter.

While hatchery supplementation has likely prevented the complete extirpation of Delta Smelt, our analysis indicates that the apparent low winter-spring survival of released adults represents a new critical bottleneck alongside the well-studied summer-fall constraints on rearing juveniles (USFWS 2024). If the goal is long-term persistence for Delta Smelt beyond continuous supplementation, improving hatchery and release protocols alone may not be sufficient. Alleviating the factors driving bottlenecks at other life stages will likely be needed for wild-born offspring to complete their life cycle (Moyle et al. 2016, 2018, Smith et al. 2021, Polansky et al. 2024). However, under current Delta Smelt supplementation practices in which releases are focused in the winter-spring, the more proximate challenge is designing targeted studies to disentangle the relative contribution of sampling bias, hatchery and release practices, and estuarine environmental conditions in driving the observed pattern of low (and possibly deteriorating) winter-spring survival. Together, these seasonal constraints underscore the broader difficulty of recovering imperiled species within heavily altered, multi-stressor ecosystems. For Delta Smelt, these ecological challenges are further complicated by the fact that benefits from conservation actions can be uncertain, yet carry measurable socioeconomic trade-offs (Mahardja et al. 2026). Species conservation rarely operates in simple and predictable environments. Instead, practitioners often must manage species protection amid limited budgets, constantly changing ecosystems, competing human needs, and incomplete science. In the face of such complexity, decision support frameworks and tools may offer a more transparent and defensible path forward (Schwartz et al. 2018, Hemming et al. 2022).

## Acknowledgments

We thank Matthew L. Nobriga for providing the original concept and framing of the study, as well as for his valuable input. We also thank the dedicated staff of the Lodi Fish and Wildlife Office for collecting the data used here. Funding for EDSM was provided by the U.S. Bureau of Reclamation under Interagency Agreement R24PG00040. During the preparation of this work, we used Gemini AI tool to help improve the clarity and flow of the manuscript. We carefully reviewed any changes to the original text, made additional edits as necessary, and we take full responsibility for the content of the manuscript. The viewpoints expressed are those of the authors and do not necessarily reflect the opinions of the U.S. Department of the Interior, the U.S. Fish and Wildlife Service, or the other member agencies of the Interagency Ecological Program.

